# Chromosomal instability and genomic evolution in gastrointestinal stromal tumors

**DOI:** 10.64898/2026.12.17.774758

**Authors:** David Gómez-Peregrina, Jon Ander Aguirre-Carrillo, Marc Arbonés, Pawel Sobczuk, Molly A. Guscott, Yulia Kremlyakova, Laia Conchillo, Davide Romandini, Jordi Rosell, Alfonso García-Valverde, Sebastian Bauer, Chiara Colombo, Armelle Dufresne, Piotr Rutkowski, Patrick Schöffski, Kjetil Boye, Marta Gut, Genís Parra, Claire C Morgan, Claudia Valverde, Sandra Castro-Boix, Stefania Landolfi, Cristina Mayor-Ruiz, Camille Stephan-Otto Attolini, Jonathan A. Fletcher, Francisco Martínez-Jiménez, Isidro Cortés-Ciriano, Jose Espejo Valle-Inclán, Nischalan Pillay, Sarah E. McClelland, César Serrano

## Abstract

Chromosomal instability (CIN) fuels cancer evolution, but its role in oncogene-driven tumors with relatively simple genomes remains poorly understood. Gastrointestinal stromal tumor (GIST) is defined by KIT or PDGFRA dependency, low mutational burden and relatively simple karyotypes. In a clinically annotated multi-omic cohort of 148 biopsies spanning the entire spectrum of GIST clinical evolution, we uncovered pervasive chromosomal alterations associated with impaired patient outcomes. Initial near-diploid tumors accumulated loss of heterozygosity (LOH) prior to whole genome duplication (WGD), which was followed by additional numerical and structural alterations, including chromothripsis, while preserving pre-WGD LOH architecture, resulting in a distinctive loss-dominant cytogenetic model of tumor progression. Single-cell clonal evolution experiments and mitotic phenotyping demonstrated ongoing CIN and rapid karyotypic diversification, while paired biopsies suggested CIN-mediated evolution under tyrosine kinase inhibitor exposure in a subset of cases. Together, these findings establish CIN as a complementary evolutionary force alongside *KIT*/*PDGFRA* dependence.

**Statement of Significance:** Our study redefines GIST progression and supports a CIN-driven model of tumor evolution characterized by chromosome loss, whole-genome doubling and catastrophic rearrangements that cumulatively reshape GIST genomes and fuel aggressive evolution. These findings expand GIST biology beyond *KIT*/*PDGFRA* oncogene addiction and nominate CIN-derived features for risk stratification and therapeutic development.

## Introduction

Chromosomal instability (CIN) is a pervasive evolutionary process in cancer characterized by ongoing chromosome missegregation, structural rearrangement and large-scale genome remodeling (1,2). CIN arises when defects in genome maintenance and mitotic fidelity foster chromosome alterations that escape cellular safeguards and propagate through successive cell divisions, leading to whole-chromosome or chromosome-arm gains and losses (numerical CIN), and structural alterations spanning focal copy-number changes to complex genomic rearrangements, including chromothripsis (structural CIN) (3–6). The resulting broad gene-dosage alteration through somatic copy-number alterations (SCNAs) and karyotypic heterogeneity provide a powerful substrate for clonal selection, adaptation to selective pressures and ultimately, tumor progression (7–12). In this context, whole-genome doubling (WGD) represents a major evolutionary transition that enables cells to tolerate chromosomal imbalances and further genome rearrangements (13–17). Although CIN is clinically associated with treatment resistance and poor prognosis (2,8–10) (also reviewed at (18,19)), its impact and evolutionary trajectories throughout cancer patients’ natural history still require better understanding. Remarkably, the contribution of CIN temporal dynamics to tumor evolution and progression appears to be lineage-dependent: while in many tumors with widespread genomic complexity chromosomal alterations arise early and accumulate modestly thereafter, there is a limited subset of cancer types displaying enrichment in genome rearrangements during later stages of disease progression (1,11,20).

Genomic complexity is central to the biology of many sarcoma subtypes, a heterogenous group of malignant neoplasms of mesenchymal origin characterized by a tumor mutational burden among the lowest in cancer and traditionally classified according to their karyotypic complexity (21,22). So-called karyotypically simple sarcomas are driven by disease-specific molecular alterations in the context of relatively stable karyotypes, whereas karyotypically complex sarcomas exhibit extensive genomic rearrangements and heterogeneous driver events, generally lacking a single disease-defining oncogenic alteration. Although CIN has been primarily deemed an evolutionary driver in karyotypically complex sarcomas (21,22), much of our broader understanding of CIN biology has originated from studies in genomically complex cancers, while its contribution to the evolution of genomically simple cancers driven by characteristic oncogenic alterations remains largely unexplored (1,2,22).

Gastrointestinal stromal tumor (GIST), the most common sarcoma subtype, represents a paradigmatic model of oncogene addiction. Most GIST are driven by oncogenic mutations in *KIT* or *PDGFRA* receptor tyrosine kinases, which remain central to disease biology from localized to heavily pretreated metastatic patients (25,26). Secondary mutations in these genes stand out as the main mechanism of resistance to tyrosine kinase inhibitors (TKIs) with *KIT/PDGFRA* inhibitory activity, from first-line imatinib to later-line agents, which remains a major clinical challenge (27,28). *KIT/PDGFRA* mutations alone are insufficient to induce malignant behavior and prior studies have identified a limited set of recurrent chromosome-arm losses, some involving tumor suppressor genes associated with aggressive phenotypes and poor outcomes (26,29,30). However, this knowledge has been generated mainly in localized disease and has not been integrated into a comprehensive framework of CIN-driven evolution (30,31). Thus, the extent to which CIN shapes GIST progression, drives the transition from simple to complex karyotypes, contributes to therapy adaptation and influences clinical outcome remain incompletely understood.

Here, integrating clinically annotated patient cohorts with genomic and transcriptomic profiling, paired tumor biopsies and experimental models, we show that CIN drives tumor evolution in GIST, infer disease-specific temporal trajectories of cytogenetic progression, and link CIN-derived features to metastatic disease, transcriptional programs and clinical outcome. By combining single-cell copy-number profiling, clonal evolution experiments, mitotic phenotyping and paired-biopsy analyses, we show that CIN is an active evolutionary process that regenerates karyotypic diversity and is reshaped by therapeutic pressure. Together, our study reframes GIST as a kinase-driven sarcoma in which CIN is not merely a late by-product of progression, but a pervasive evolutionary force whose genomic consequences emerge in early stages of tumor evolution and fuels genome complexity for tumor adaptation and aggressive disease.

## Results

### Capturing the clinical and molecular spectrum of GIST

Through a European collaboration across sarcoma reference centers, we assembled *GISTomics*, a clinically annotated cohort of 62 patients comprising 68 fresh-frozen tumor biopsies profiled by tumor-only whole-exome sequencing (WES) and mRNA sequencing (mRNA-seq). Unlike prior multi-omic studies (26,31), this cohort captures the broad clinical spectrum of GIST, from localized treatment-naïve tumors to multi-TKI-refractory metastatic disease (**Fig. 1A**).

**Figure 1.**
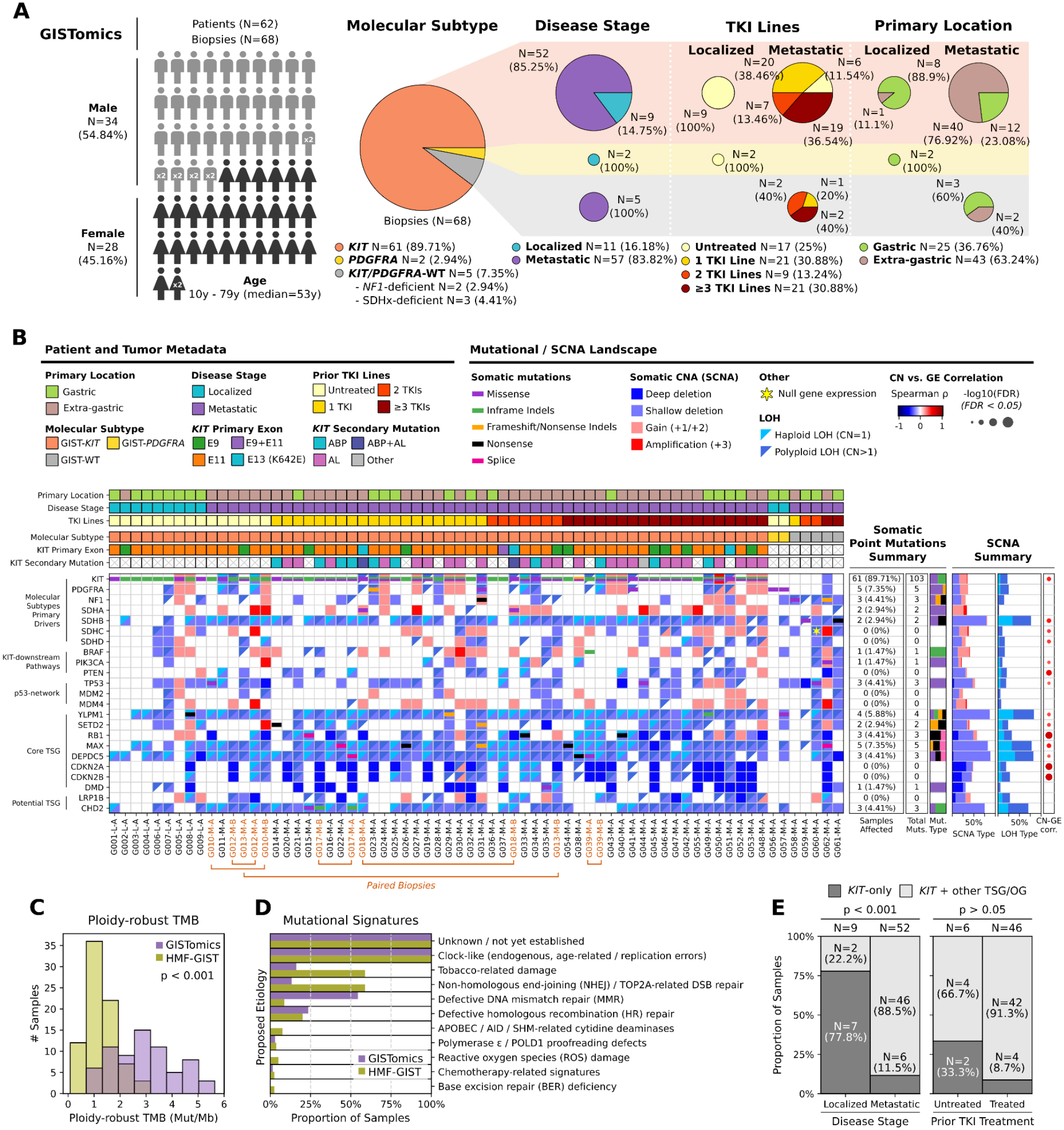
Clinical, molecular and genomic landscape of GISTomics. **(A)** Cohort overview (N=62 patients; N=68 biopsies), including sex and age at diagnosis, distribution of molecular subtypes (*KIT*-mutant, *PDGFRA*-mutant, *KIT/PDGFRA*-wild-type [WT]), and subtype breakdown by disease stage (localized versus metastatic), prior tyrosine kinase inhibitor (TKI) exposure, and primary tumor location (gastric versus extra-gastric). Patients contributing paired synchronous or longitudinal biopsies are indicated by x2. **(B)** Integrated oncoprint representation of somatic alterations across GISTomics biopsies. Columns represent individual biopsies and rows display selected genes grouped by biological function; tiles indicate somatic point mutations/indels, somatic copy-number alterations (SCNAs) and loss of heterozygosity (LOH) events. Clinical and molecular annotations (top) include primary location, disease stage, number of prior TKI lines, molecular subtype, *KIT* primary exon, and *KIT* secondary mutation domain (ABP, ATP-binding pocket; AL, activation loop). Paired biopsies are highlighted and connected by brackets. Gene-level summaries (right panels) display alteration prevalence and mutation type proportions, SCNA and LOH categories, and gene-dosage associations measured by Spearman correlation between copy number and gene expression (only FDR-adjusted p-values <0.05 are shown). **(C)** Ploidy-robust tumor mutational burden (TMB; mutations/Mb) in GISTomics compared with HMF-GIST (Welch’s t-test; p-value shown). **(D)** Prevalence of COSMIC mutational signature etiologies across both cohorts. **(E)** Proportion of *KIT*-mutant GIST biopsies harboring only *KIT* alterations versus additional cancer-gene co-alterations, stratified by disease stage (localized versus metastatic) and, among metastatic biopsies, by prior TKI exposure (untreated versus pretreated). Group sizes and proportions are indicated (χ^2^ tests; p-values shown).

The cohort included the three GIST molecular subgroups, which were represented in the expected proportions for a series enriched in metastatic cases. Within the *KIT*-mutant molecular subgroup (61/68, 89.7%), tumors encompassed both localized (9/61, 14.8%) and predominantly metastatic cases (52/61, 85.2%). While all localized and a minority of metastatic biopsies were treatment-naïve (15/61, 24.6%), most had been exposed to TKIs, including progression on first-line imatinib (n=20), second-line therapy (n=7), or ≥3 lines (n=19). Localized tumors were primarily gastric (8/9), whereas metastatic primaries more frequently arose from extra-gastric sites, particularly the small bowel (40/52) (**Fig. 1A,B**). *PDGFRA*-mutant tumors (2/68, 2.9%) consisted of localized gastric GISTs harboring the common D842V mutation, associated with primary imatinib resistance and sensitivity to avapritinib, whereas *KIT/PDGFRA*-wild-type (WT) cases (5/68, 7.4%) comprised metastatic, TKI-pretreated tumors, representing intrinsically TKI-refractory subtypes including NF1- (n=2) and SDHx-deficient (n=3) tumors, thereby capturing rare but clinically relevant subtypes (26).

To validate key findings, we analyzed an independent whole-genome sequencing (WGS) cohort from the Hartwig Medical Foundation (HMF-GIST), comprising 77 patients and 80 tumor-normal biopsies (3 paired cases). Owing to limited clinical annotation, this cohort was used for validation purposes and for specific analyses requiring whole-genome resolution (**Suppl. Fig. 1**).

### KIT dependency dominates the GIST somatic landscape

Both GISTomics and HMF-GIST cohorts exhibited low ploidy-adjusted tumor mutational burdens (TMB; median: 2.88 and 1.15 mut/Mb, respectively), dominated by clock-like aging mutational signatures (SBS1/5 and ID1/2), as previously described (**Fig. 1C,D; Suppl. Fig. 2**) (26,31). Gene-level positive selection of non-synonymous mutations (dN/dS) confirmed *KIT* as the top oncogenic driver in both cohorts, dominating the GIST mutational landscape (**Fig. 1B; Suppl. Fig. 3**). Primary *KIT* mutations clustered in the juxtamembrane domain (exon 11; 77%), followed by the extracellular (exon 9; 16.4%) and kinase domains (exon 13; 4.9%). Secondary *KIT* mutations were restricted to TKI-pretreated metastatic biopsies (36/46, 78.3%), predominantly affecting the activation loop (exons 17/18; 63.9%) and ATP-binding pocket (exons 13/14; 27.8%), including dual alterations (5.6%) and two cases with *cis*-compound mutations (**Fig. 1B; Suppl. Fig. 4**) (26,32). In addition, mutant allele dosage was frequently increased through LOH (26.2%), copy-number gains (16.4%), or amplifications (1.6%). These patterns were consistently recapitulated in the independent HMF-GIST cohort, thus underscoring *KIT* as the central oncogenic driver and primary mediator of TKI resistance in GIST (**Suppl. Fig. 5**).

Few additional genes were identified as disease drivers, each altered at low frequency. These included known drivers of GIST progression *YLPM1*, *MAX*, *TP53* and *RB1* (30,31,33) (**Fig. 1B; Suppl. Fig. 3, 5)**. Integration of somatic point mutations and SCNAs identified recurrent mechanisms of biallelic inactivation affecting GIST-associated tumor suppressors, including combined point mutations and LOH (e.g., *MAX*, *DEPDC5*, *RB1*) or deep deletions (e.g., *CDKN2A/B*, *DMD*, *RB1*), often correlated with reduced gene expression (**Fig. 1B; Suppl. Fig. 5, 6**). These observations indicate that SCNA-mediated mechanisms contribute to the genomic evolution of GIST. Accordingly, these alterations were significantly enriched in metastatic disease (**Fig. 1E**), but showed no significant association with TKI exposure among metastatic tumors (**Fig. 1E**), suggesting a role in tumor progression rather than direct TKI resistance, which remains primarily mediated by secondary *KIT* mutations. Together, these findings highlight the enrichment of SCNA- and LOH-mediated cancer-gene alterations in metastatic GIST, pointing to a broader role for genome remodeling beyond *KIT*-driven oncogenesis.

### CIN is pervasive and defines the genome-wide architecture of GIST

Prior studies, including ours, have identified a limited number of recurrent chromosome-arm alterations in GIST (26,29,31), although their extent and association with CIN across GIST evolution remain incompletely understood. Genome-wide analysis of allele-specific SCNA profiles revealed widespread genomic alterations accumulating during tumor evolution across both GIST cohorts (**Suppl. Fig. 7, 8**), including whole-genome doubling (WGD) in 63.2% of GISTomics and 25.0% of HMF-GIST biopsies (**Fig. 2A**). Ploidy and WGD estimates from GISTomics tumor-only WES were benchmarked against DNA-content measurements by flow cytometry in 43 biopsies, showing strong agreement with only four discordant estimates that required corrections (Pearson r=0.84, p<0.001; **Suppl. Fig. 9**; **Suppl. Notes 6.1**) (34). After correction, validation of ploidy and WGD estimates in GISTomics improved cross-cohort comparability, enabling harmonized yet independent analyses of CIN landscapes in both cohorts. Accordingly, genome-wide CIN-associated metrics, including fraction of the genome altered (FGA), fraction of aneuploid chromosome-arms (aneuploidy score), and LOH fraction, were concordantly elevated in GISTomics and HMF-GIST (**Fig. 2A,B**; **Suppl. Notes 2,4.1**), indicating that CIN is a reproducible and cohort-independent feature of GIST genomes. The cohorts nonetheless differed in ploidy composition and copy-number burden (CNb), defined as the total number of copy-number segments, with the latter potentially influenced by differences in sequencing resolution and copy-number inference.

**Figure 2.**
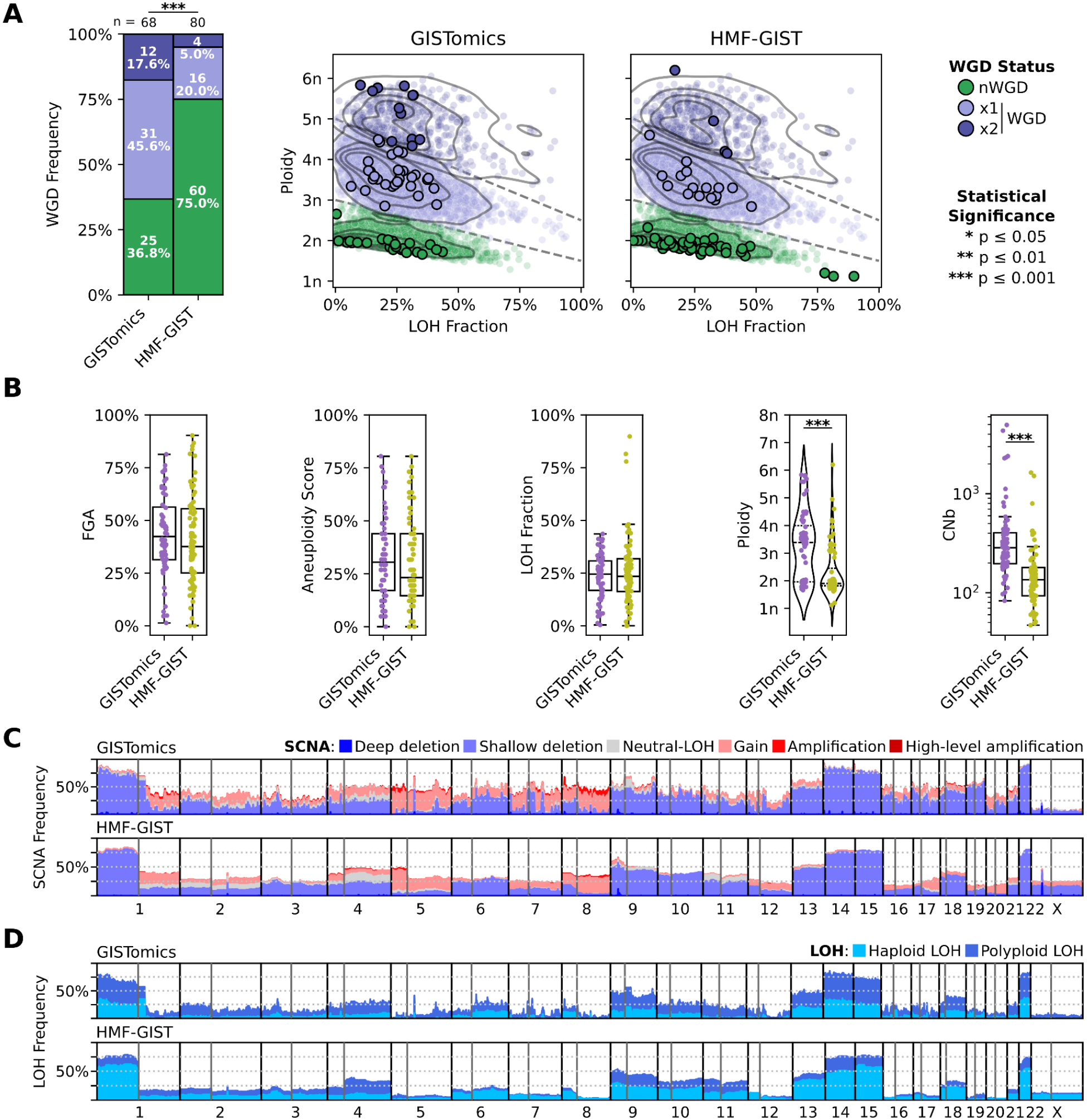
Genome-wide chromosomal instability landscapes across GIST genomes. **(A)** WGD inference using an LOH-adjusted ploidy model. Left, stacked bars compare WGD status frequencies across cohorts. Right, scatterplots show estimated ploidy (y-axis) versus genome-wide LOH fraction (x-axis). Large circles with black outlines represent individual GISTomics or HMF-GIST biopsies, colored according to WGD status (nWGD, non-WGD; x1 WGD, one WGD event; x2 WGD, two WGD events). Smaller, semi-transparent circles without outlines represent TCGA pan-cancer reference samples, with grey kernel density contours illustrating their distribution. **(B)** Cohort comparisons of genome-wide CIN metrics, with each dot representing one biopsy: fraction of genome altered (FGA; proportion of the genome affected by SCNA losses, gains or copy-neutral LOH), aneuploidy score (fraction of chromosome-arms affected by arm-level gains or losses), LOH fraction (combined haploid and polyploid LOH), tumor ploidy, and copy-number burden (CNb; total number of copy-number segments). **(C)** Recurrent chromosome-level SCNA patterns across cohorts. For each chromosome (1-22, X), stacked areas show the fraction of tumors with deep deletions, shallow deletions, copy-neutral LOH, gains, amplifications and high-level amplifications. **(D)** Recurrent chromosome-level LOH patterns across cohorts, showing the fraction of tumors with haploid and polyploid LOH per chromosome.

We next examined whether these genome-wide alterations followed recurrent chromosomal patterns. SCNA profiles revealed conserved landscapes across both cohorts, characterized by a predominance of losses over gains relative to baseline tumor ploidy and a non-random distribution of events (**Fig. 2C**). LOH was similarly widespread and followed patterns paralleling recurrent chromosomal losses, encompassing both haploid LOH (single-copy retention) and polyploid LOH (multiple copies of a single parental allele) (**Fig. 2D**). At the arm level, recurrent aneuploidies recapitulated well-established alterations in GIST (26,31), including losses of 1p, 9p/q, 13q, 14q, 15q and 22q, while extending the recurrent alteration landscape to additional losses and gains (**Suppl. Fig. 10**). Pairwise co-occurrence and mutual exclusivity analysis of arm-level aneuploidies further revealed recurrent co-segregation of p and q arms within the same chromosome, either as losses or gains, suggesting that several recurrent aneuploidies may arise through whole-chromosome missegregation rather than independent arm-level events (**Suppl. Fig. 11**) (16). Together, despite GIST being historically considered as genomically simple sarcomas, these findings establish CIN as a pervasive evolutionary process leading to recurrent, nonrandom patterns of chromosomal alterations.

### Evolutionary CIN trajectories from near-diploid to WGD GIST

To understand CIN-driven evolution in GIST, we first stratified tumors by WGD status (14–16). Across both cohorts, WGD tumors showed increased CNb and higher TMB. However, this apparent TMB increase was consistent with the greater DNA content of WGD genomes, as previously described (15), since ploidy adjustment reversed the association in GISTomics and eliminated the difference in HMF-GIST (**Fig. 3A, Suppl. Fig. 12A**). Thus, WGD-associated genomic complexity in GIST is primarily reflected by copy-number remodeling rather than by the accumulation of point mutations. Furthermore, nWGD tumors were primarily shaped by SCNA losses and largely captured by FGA and aneuploidy score, supporting numerical CIN as a major contributor to genome-wide alteration burden (**Fig. 3B,C,E; Suppl Fig 12B,C,E, 13**). By contrast, WGD tumors showed higher CNb, broader FGA and increased aneuploidy scores, consistent with a CIN-permissive state (14–16). Importantly, WGD did not restore the loss-dominant architecture of GIST genomes, but rather amplified it with the accumulation of further losses and prominent gains (**Fig. 3B,C,E; Suppl Fig 12B,C,E, 13**), further confirming preserved patterns of copy-number remodeling during GIST evolution.

**Figure 3.**
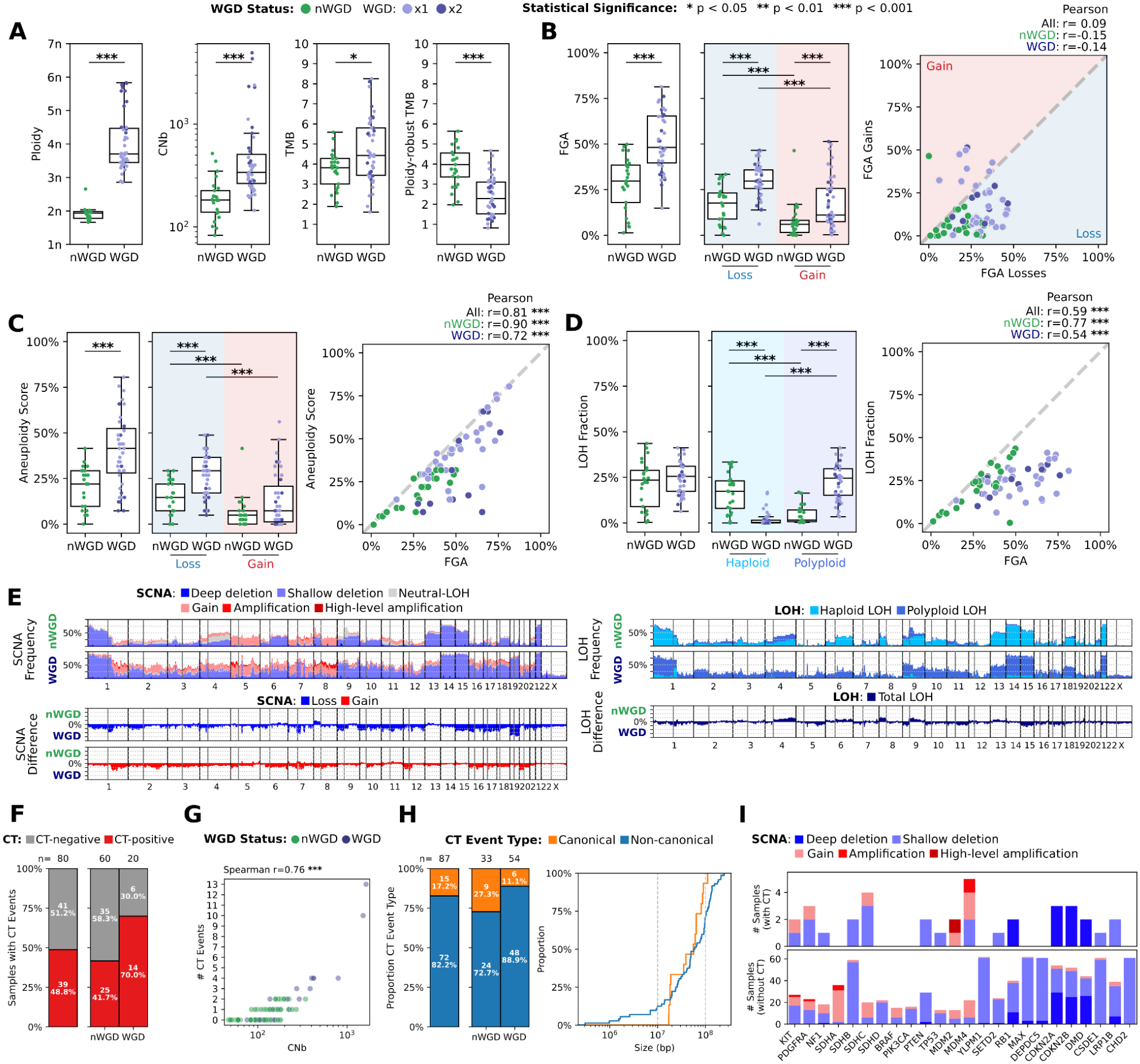
WGD reshapes CIN dynamics in GIST. (A-E) GISTomics (WES) biopsies stratified by WGD status. **(A)** Tumor ploidy, CNb, tumor mutational burden (TMB) and ploidy-robust TMB by WGD status. **(B)** Overall FGA and decomposed into SCNA losses and gains, and the relationship between FGA-loss and FGA-gain per sample (shaded quadrants indicate gain- versus loss-dominant genomes; dashed line, equality). **(C)** Aneuploidy score (AS; fraction of chromosome-arms with ≥70% of their length gained or lost) and its loss/gain components, and correlations between AS and FGA (overall, and separately for losses and gains; dashed line, equality). **(D)** Genome-wide LOH fraction and its decomposition into haploid and polyploid LOH, with correlations between LOH fractions and FGA. **(E)** Genome-wide recurrent SCNA and LOH profiles in nWGD and WGD tumors. For each chromosome (1-22, X), stacked tracks summarize the fraction of tumors with SCNA categories (deep deletion, shallow deletion, neutral-LOH, gain, amplification, high-level amplification) and LOH categories (haploid and polyploid), with bottom tracks showing nWGD-WGD differences for losses, gains and total LOH. **(F-I)** HMF-GIST (WGS) analyses of chromothripsis events. **(F)** Proportion of tumors with ≥1 chromothripsis (CT) event, stratified by WGD status. **(G)** Association between CT burden and CNb assessed using Spearman correlation. **(H)** CT event composition and size distribution: canonical CT regions (two-state oscillation) versus non-canonical regions (≥3 states), and empirical cumulative distribution functions (ECDFs) of CT region sizes (dashed lines at 10Mb and 100Mb). **(I)** Gene-level SCNA events overlapping CT regions (top) versus SCNAs not explained by CT, stratified by SCNA category.

The allelic configuration of LOH differed markedly by WGD status despite similar overall LOH proportions (**Fig. 3.D, Suppl. Fig. 12D**). nWGD tumors accumulated extensive haploid LOH, consistent with progressive genome-wide allele loss, whereas WGD tumors showed increased polyploid LOH, thus indicating that genome losses likely occurred before WGD and were propagated into the polyploid state (**Fig 3.E; Suppl. Fig. 12E**). To contextualize this finding beyond GIST, we leveraged pan-cancer and pan-sarcoma data from The Cancer Genome Atlas (TCGA) and Genomics England (GEL) (see **Methods**; **Suppl. Fig. 14A,B**). Across tumor types, the median haploid LOH fraction in nWGD tumors correlated with the proportion of WGD tumors, consistent with previous pan-cancer observations linking extensive allele loss to genome doubling (**Suppl. Fig. 14A**) (14). Moreover, within GIST, genome-wide haploid LOH profiles in nWGD tumors closely mirrored polyploid LOH profiles in WGD tumors (**Fig 3.E, Suppl. Fig. 14B**), further supporting that recurrent allele losses are acquired before WGD and retained after genome doubling, as it has been observed before in some tumor models (**Suppl. Fig. 14B, 15**) (14). To further explore whether haploid LOH accumulation imposes selective constraints that may favor WGD in GIST, we measured dN/dS ratios in cancer genes and GIST-specific essential genes (**Suppl. Fig. 14C-E**). As expected, cancer genes showed positive selection among preWGD mutations, including those occurring in LOH regions (**Suppl. Fig. 14E**). However, GIST-specific essential genes demonstrated context-dependent selection: preWGD mutations in regions without LOH (noLOH) showed positive selection, whereas mutations affecting LOH loci did not (**Suppl. Fig. 14E**). Although dN/dS estimates in LOH loci did not fall significantly below neutrality, the absence of positive selection may still reflect purifying constraints due to limited sensitivity by the characteristically low TMB of GIST. Altogether, these results suggest that progressive allelic loss through LOH may impose selective constraints on mutations affecting essential genes, supporting a model in which WGD provides increased copy-number buffering during subsequent genomic remodeling.

To further situate GIST within a broader evolutionary framework, we compared its CIN architecture with epithelial and mesenchymal pan-cancer entities from TCGA and GEL, using low- and high-CIN tumor types as references (**Suppl. Fig. 16**) (22), and decomposing each tumor’s CNb by segment size as a proxy for structural, mixed, and numerical CIN contributions (2,35). GIST CN segment-size architecture is characterized by both large recurrent CN segments and small focal alterations resembling tumors such as colorectal or breast cancer. However, GIST followed this trajectory through a distinctive loss-dominant pattern of cytogenetic progression, rather than the more balanced or gain-rich aneuploidy landscapes observed in some cancer entities (**Suppl. Fig. 15A, 16A**). In the pan-sarcoma context, while traditionally regarded as a genomically simple sarcoma, GIST displayed more chromosomal complexity than fusion-driven entities such as synovial sarcoma, yet differed from prototypical complex sarcomas, whose higher CNb is predominantly driven by small focal CN segments (**Suppl. Fig. 15B, 16B**). This pattern suggests a stronger contribution of structural CIN to the evolution of these complex sarcomas, resulting in spikier SCNA profiles and highly rearranged genomes. Thus, GIST may represent an intermediate and distinct category of genomically complex sarcoma, shaped by combined numerical and structural CIN across GIST evolution.

We further investigated how numerical and structural CIN remodel GIST genomes through the dissection of CNb by segment-size class and SCNA category (see **Suppl. Notes 4.4**). Deep deletions, shallow deletions and gains were enriched among focal segments in both nWGD and WGD tumors, whereas focal amplifications reached significance only in WGD samples. By contrast, copy-number normal segments were enriched among large-scale. Although large-scale events such as aneuploidies contributed most strongly to FGA and aneuploidy scores, confirming a major role for numerical CIN in GIST genome remodeling, focal SCNAs represented a substantial fraction of CNb while contributing less to genome-wide metrics such as FGA. WGD tumors showed enrichment of broader and more complex segment classes, consistent with the CIN-permissive state described above and confirming that structural CIN is also relevant in GIST genome evolution. Accordingly, we next explored whether chromothripsis represents a recurrent mechanism of structural CIN (**Suppl. Fig. 17A**) (6). Chromothripsis affected at least one chromosome in 48.8% of HMF-GIST tumors and was more frequent in WGD (n=14/20, 70.0%) than nWGD tumors (n=25/60, 41.7%; χ^2^ p=0.052; **Fig 3F**). Chromothripsis burden was strongly correlated with CNb, linking chromothripsis to broader structural genome complexity (**Fig 3G**). Most chromothriptic events were non-canonical (72/87, 82.8%), whereas canonical chromothripsis was less frequent (15/87, 17.2%), with no major differences by WGD status (**Fig 3H**). Importantly, chromothriptic regions overlapped gene-level SCNAs affecting key oncogenes and tumor suppressors in 12.5% of biopsies (n=10/80), including a *MDM2* high-level amplification (n=1), *MDM4* gain (n=1), *RB1* deep deletion in paired biopsies from one patient (n=2), *CDKN2A/B* deep deletions (n=3), and *DMD* deep deletions (n=3) (**Fig 3I, Suppl. Fig 17B-M**). Collectively, this evidence reveals higher genomic complexity in GIST than previously appreciated, driven by combined structural and numerical CIN, with WGD representing a major evolutionary route toward polyploid complex genomes.

### Aneuploidies and LOH are associated with metastatic transition and poor outcome

We next assessed CIN-driven evolution across the GIST clinical spectrum in the GISTomics cohort. WGD was present in 45.5% of localized tumors and did not differ significantly by disease stage (χ^2^ p=3.04E-01), indicating that WGD is not restricted to metastatic disease and that CIN can arise in early disease stages (**Fig. 4A**). By contrast, metastatic tumors showed higher rates of CIN-related features, with LOH and aneuploidy providing the clearest separation between localized and metastatic disease (**Fig. 4A**). SCNA and LOH profiles and chromosome-arm level alterations showed recurrent patterns that were more accentuated in metastatic disease, thus supporting a model of gradual cytogenetic progression (**Fig. 4B, Suppl. Fig. 18**). Differential gene expression and gene-set enrichment analyses showed consistent enrichment of proliferation-associated programs in both WGD and high-FGA tumors, including the CINSARC and Cristescu proliferation signatures (**Fig. 4C, Suppl. Fig. 19**) (36,37). Per-sample enrichment scores for these signatures were also higher in metastatic than localized tumors, consistent with an association between the CIN-enriched metastatic state and increased proliferative activity (**Fig. 4A**). These results suggest that metastatic GIST may acquire aggressive phenotypes through the combined effects of CIN-mediated genome remodeling, tumor suppressor disruption and enhanced proliferative capacity.

**Figure 4.**
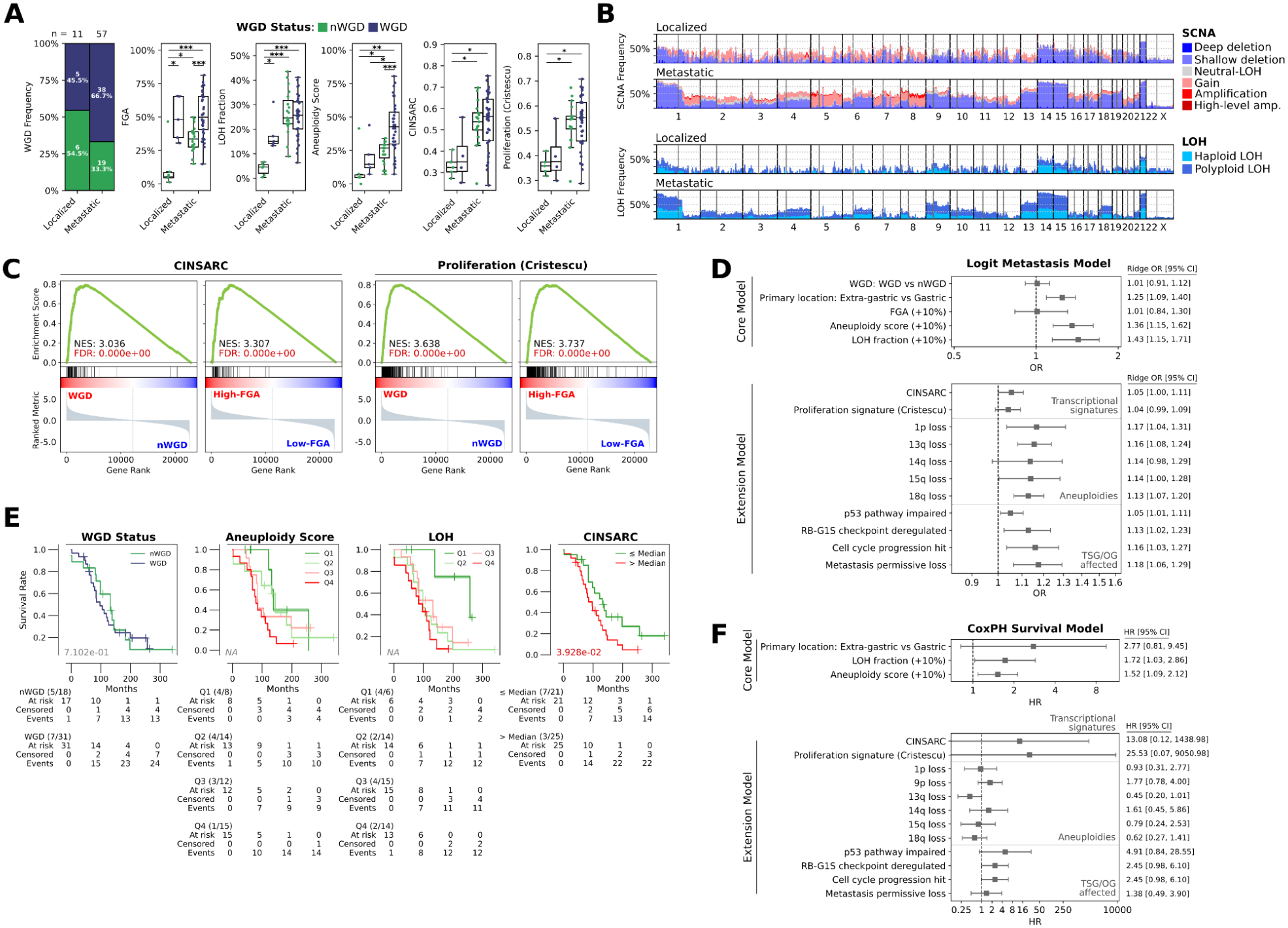
Clinical and biological consequences of CIN in GIST. **(A)** WGD frequency, genome-wide CIN metrics and transcriptional signature scores stratified by disease stage and WGD status. Stacked bars show the proportion of nWGD and WGD tumors in localized and metastatic GIST. Boxplots compare fraction of genome altered (FGA), LOH fraction, aneuploidy score, CINSARC score and proliferation score across groups. **(B)** Genome-wide recurrent SCNA and LOH profiles in localized and metastatic tumors across chromosomes 1–22 and X. SCNA tracks show losses, gains and copy-neutral LOH; LOH tracks show haploid and polyploid LOH. **(C)** Gene set enrichment analysis (GSEA) of CINSARC and proliferation signatures using genes ranked by differential expression between WGD versus nWGD tumors and high-FGA versus low-FGA tumors. Normalized enrichment scores (NES) and FDR values are shown in each plot. **(D)** Ridge-penalized logistic regression models for metastatic disease. The core model includes primary tumor location, WGD status and continuous CIN metrics. Extended models add candidate biomarkers one at a time, including transcriptional signatures, altered TSG/OG modules and recurrent arm-level aneuploidies differentially enriched between localized and metastatic tumors. For continuous CIN metrics, odds ratios are reported per 10 percentage-point increase. Points indicate odds ratios and horizontal bars indicate 95% confidence intervals. Altered TSG/OG modules: p53 pathway (*TP53*, *MDM2*, *MDM4*), RB/G1-S checkpoint (*CDKN2A*, *CDKN2B*, *RB1*, *MAX*), cell-cycle progression (*TP53*, *MDM2*, *MDM4*, *CDKN2A*, *CDKN2B*, *RB1*, *MAX*), KIT downstream pathway genes (*PIK3CA*, *PTEN*, *DEPDC5*, *BRAF*, *NF1*), chromatin/epigenetic regulators (*SETD2*, *YLPM1*, *CHD2*) and metastasis-associated genes (*DMD*, *TP53*, *RB1*, *CDKN2A*, *CDKN2B*).**(E)** Kaplan-Meier overall survival analyses in metastatic GIST stratified by WGD status, aneuploidy score quartiles, LOH fraction quartiles and CINSARC score dichotomized at the median. Time is shown in months. Log-rank P values are shown in each plot, and values highlighted in red indicate statistically significant comparisons. Numbers in parentheses next to each group label indicate the number of events and the total number of patients in that group, respectively. Risk tables below each plot show, for each time interval, the number of patients at risk, censored and experiencing an event. **(F)** Cox proportional-hazards models for overall survival in metastatic GIST. The core Cox model includes the variables associated with metastatic transition in the logistic framework: primary tumor location, LOH fraction and aneuploidy score. Extended models add candidate biomarkers one at a time, including transcriptional signatures, altered TSG/OG modules, recurrent aneuploidies associated with metastatic transition and arm-level alterations associated with shorter OS in univariate Kaplan-Meier analyses. For continuous CIN metrics, hazard ratios are reported per 10 percentage-point increase. Points indicate hazard ratios and horizontal bars indicate 95% confidence intervals. ▪FDR < 0.1, *FDR < 0.05, **FDR < 0.01, ***FDR < 0.001.

In order to identify CIN features associated with metastatic presentation while accounting for correlations among genomic variables, we used multivariable logistic regression models with ridge penalization (**Fig. 4D, Suppl. Fig. 20A-C**). Extra-gastric primary location, aneuploidy score and LOH fraction showed the strongest independent associations with metastatic disease, whereas FGA and WGD did not provide additional information once these variables were considered together (**Fig. 4D**). Extension models including metastatic-enriched arm losses, progression-associated gene modules and proliferation signatures supported the same conclusion. Therefore, LOH and aneuploidy burden are two robust CIN features associated with metastatic presentation (**Fig. 4D, Suppl. Fig. 20C**). We next asked whether CIN-related features were also associated with outcomes in patients with metastatic, *KIT*-mutant GIST. In Kaplan-Meier analyses, CIN metrics were not significantly associated with overall survival, but various metastatic-enriched arm losses, tumor suppressor alterations and pathway-level gene modules showed adverse trends (**Fig. 4E, Suppl. Fig. 21**). However, in a fitted multivariable Cox proportional-hazards model both LOH burden and aneuploidy score were the only factors independently associated with impaired overall survival (**Fig. 4F**). Extension models did not supersede the core CIN metrics (**Fig. 4F, Suppl. Fig. 20D**). Together, these analyses indicate that LOH and aneuploidy burden are associated not only with metastatic presentation, but also with adverse prognosis in metastatic GIST, independently of primary tumor location and other progression-associated genomic or transcriptional features.

### Generalized model of CIN-driven cytogenetic evolution in GIST

GIST progression from near-diploid genomes to complex karyotypes offers a suitable cancer model for studying how genomic alterations accumulate within a CIN-permissive background. Various chromosome-arm losses are known to be part of GIST cytogenetic progression (26,29,31), and we further identified new recurrent losses and gains (**Fig. 2E, 3E**). Collectively, these observations support a new generalized temporal model of GIST cytogenetic and clinical evolution (**Fig. 5**). Localized tumors are characterized by lower CIN burden and early LOH. During early metastatic progression, additional recurrent losses accumulate, suggesting a potential role for these events in metastatic dissemination or, alternatively, fitness advantage. Advanced metastatic disease shows broader chromosomal complexity and further chromosomal alterations, with WGD lately restoring allelic redundancy and favoring further CIN. By contrast, although CIN provides a major framework for understanding cytogenetic progression in GIST, specific metastatic cases (G054, G035 and G044) showed comparatively low aneuploidy burden despite advanced disease status, suggesting that some tumors may evolve through less CIN-dependent routes (**Fig. 4A**; **Suppl. Fig. 8A**, **10A**).

**Figure 5.**
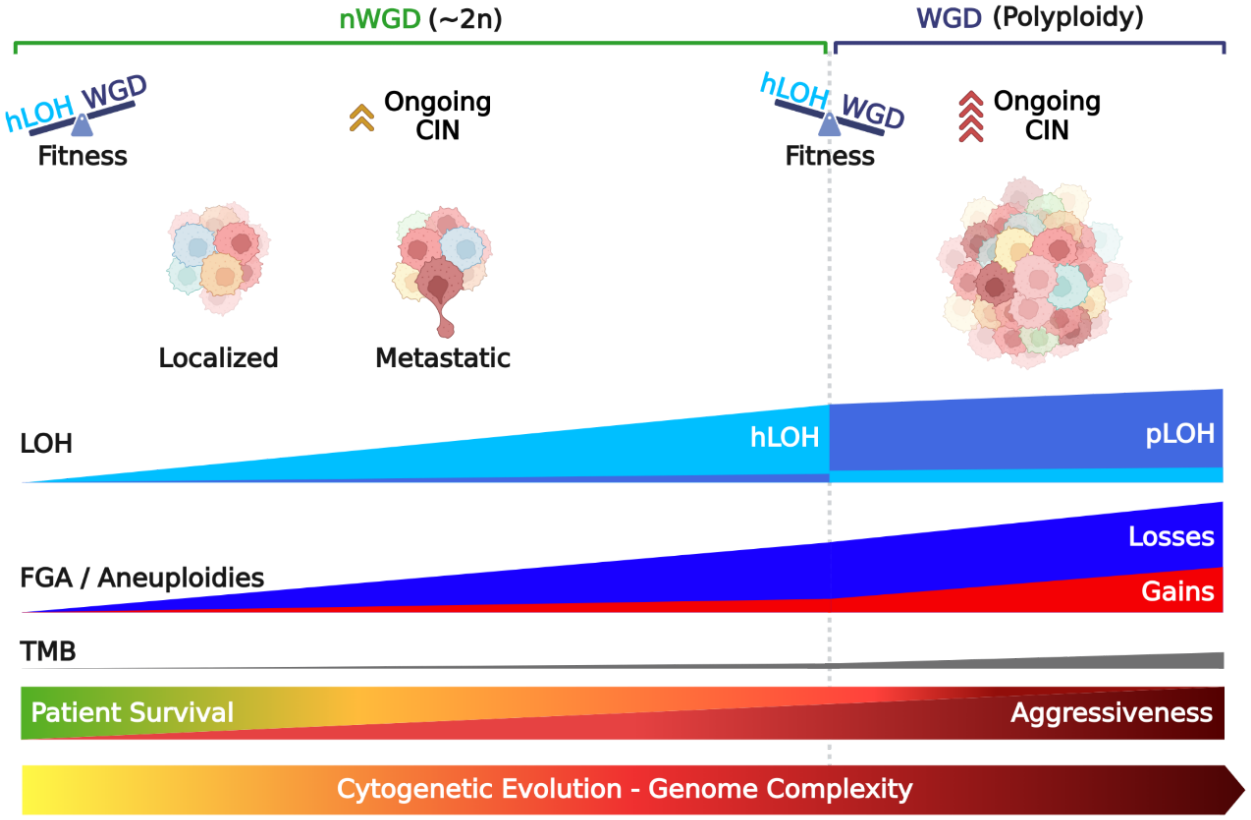
Generalized model of GIST cytogenetic evolution. Early recurrent losses arise in near-diploid states and are followed by additional preWGD losses likely associated with metastatic transition. WGD generates a polyploid state that may buffer LOH-associated fitness costs and enables continued CIN accumulation. The model summarizes the progressive increase in CNb, LOH, FGA and aneuploidy burden, the comparatively limited contribution of TMB, and the emergence of increasingly aggressive, karyotypically complex tumors associated with poorer patient outcome. N-CIN: numerical CIN; S-CIN: structural CIN.

### Ongoing CIN reshapes GIST genomes during clonal expansion

Because genomic profiling of tumor biopsies captures the accumulated consequences of CIN, we further interrogated ongoing CIN dynamics in two patient-derived, *KIT*-mutant metastatic GIST cell line models, GIST-T1 and GIST-VH715, the latter a newly established GIST line generated in our laboratory. Bulk-WGS profiling showed that both models harbored clinically-relevant, imatinib-sensitive, *KIT* exon 11 driver mutations; displayed loss-dominant copy-number profiles, high FGA, extensive LOH and WGD genomes; and recurrent arm-level alterations (**Suppl. Fig. 24, 25**), thus recapitulating the CIN-permissive pattern described in patients (**Fig. 5E**). While GIST-T1 had a *TP53* homozygous deletion, GIST-VH715 retained an intact p53-MDM2-p21 response (**Suppl. Fig. 25, 26**), thus providing two complementary systems to study ongoing CIN in patient-relevant GIST genomic backgrounds.

To first quantify baseline ongoing CIN, we isolated single-cell clones from both models and profiled parental and clonal populations after ~16-18 estimated population doublings using single-cell low-pass WGS (scLP-WGS). For each population, we inferred an ancestral CN profile to identify *de novo* SCNAs acquired during clonal outgrowth (see Methods, **Suppl. Fig. 27A-C**). Inferred median ploidies closely matched flow cytometry and bulk-WGS measurements (**Suppl. Fig. 24D-G**). We also generated *in silico* clonal populations retaining historical CIN but lacking newly acquired SCNAs as negative controls of ongoing CIN (**Suppl. Fig. 27C**). Both GIST-T1 and GIST-VH715 showed ongoing CIN during clonal outgrowth (**Fig. 6A**, **Suppl. Fig. 28**). *De novo* SCNAs were dominated by losses, recapitulating the loss-dominance observed in patients. Subclonal WGD events emerged spontaneously in both models, characterized by broad SCNA gains affecting more than 80% of the genome and approximately doubling cell ploidies (**Suppl. Fig. 28A**). These events appeared near terminal branches of phylogenetic trees, suggesting late acquisition during clonal outgrowth (**Suppl. Fig. 27**). Across populations, branch lengths correlated with CNb accumulated since outgrowth, supporting CNb as a surrogate of cellular divergence (**Fig. 6B**). Therefore, the broad distributions of *de novo* CNb, their variable contribution to FGA and their locus-specific distribution indicated that ongoing CIN shapes distinct evolutionary trajectories across parental and clonal populations within only a few mitoses.

**Figure 6.**
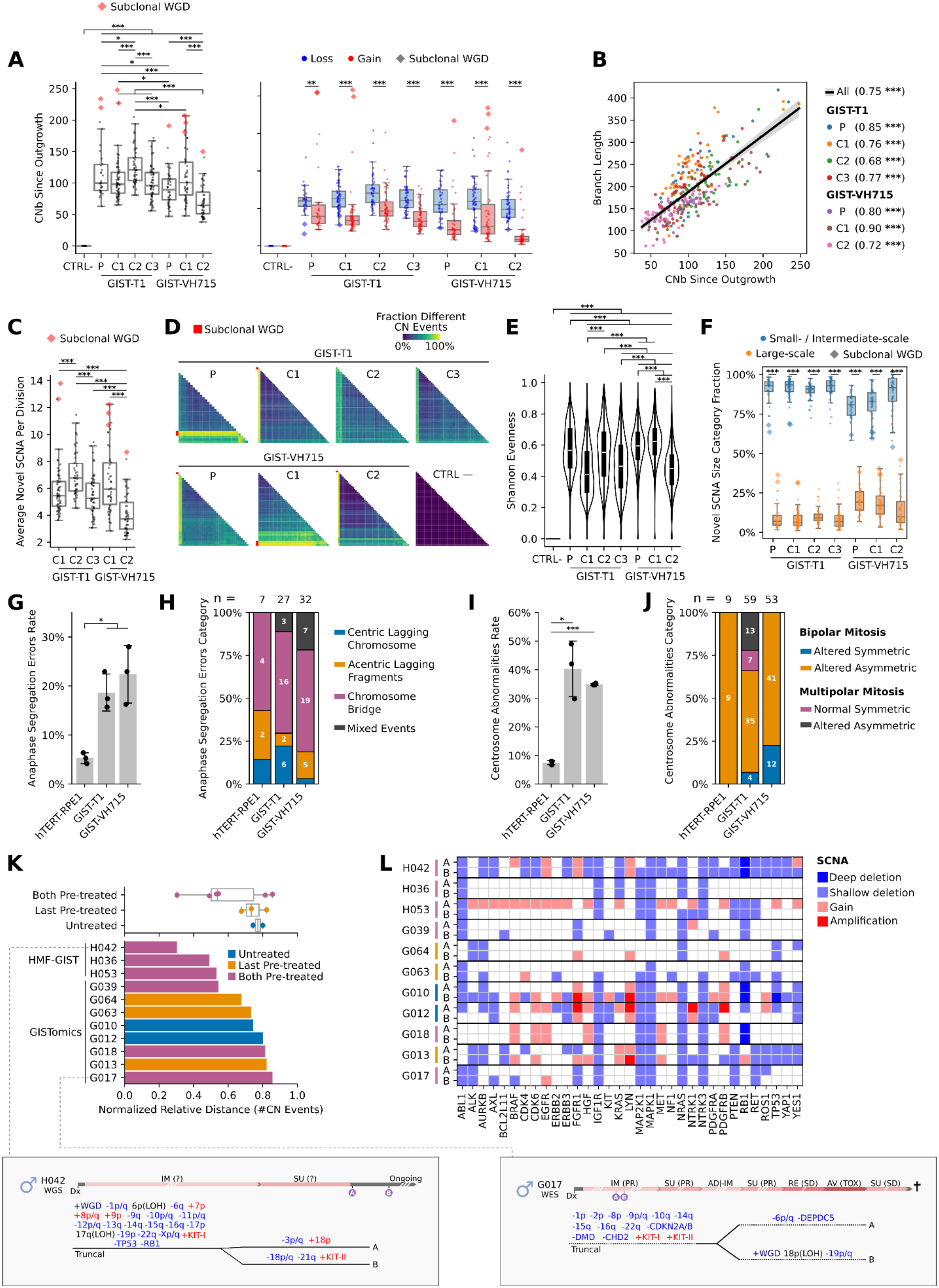
Ongoing CIN mirrors patient tumor evolution, rapidly restores karyotypic diversity, and may seed TKI-associated adaptation in GIST. **(A)** Single-cell copy-number burden (CNb), defined as the number of de novo copy-number (CN) segments acquired since outgrowth, in GIST-T1 and GIST-VH715 parental populations (P), single-cell-derived clonal populations (C1-C3) and an in silico negative control representing absence of ongoing CIN. CNb is shown overall and decomposed into newly acquired CN losses and gains. Diamond-shaped markers indicate cells with subclonal WGD events. **(B)** Pearson correlations between single-cell CNb acquired since outgrowth and MEDICC2 phylogenetic branch length from the inferred ancestral genome to each sequenced single cell. Branch length represents the cumulative number of CN events inferred during clonal expansion, whereas CNb quantifies the number of de novo CN segments detected relative to the ancestral CN state. Correlations are shown across all cells and within each parental or clonal population, with the strong positive associations supporting single-cell CNb as a surrogate measure of ongoing CIN-driven evolutionary divergence. **(C)** Ongoing CIN rates across single-cell-derived clonal populations, estimated for each cell as the average number of newly acquired SCNAs per cell division using the inferred number of mitoses (population doublings) during the period of clonal expansion. **(D)** Pairwise single-cell copy-number divergence within each population. Each heatmap compares all pairs of cells from the same parental or clonal population; each pixel represents one cell-to-cell comparison and is colored by the fraction of the genome with discordant CN states. Low values indicate highly similar karyotypes, whereas higher values indicate greater intrapopulation CN heterogeneity generated during outgrowth. Red ticks indicate cells with subclonal WGD events. The in silico negative control illustrates the expected pattern in the absence of ongoing CIN, with zero pairwise divergence across all cells. **(E)** Shannon evenness distributions across genomic loci, summarizing intrapopulation CN heterogeneity in each parental or clonal population. For each genomic locus, Shannon evenness quantifies how evenly different CN states are represented across single cells, ranging from 0 to 1. Values near 0 indicate uniform CN states across the population, whereas values approaching 1 indicate that multiple CN states are represented at similar frequencies, reflecting greater cell-to-cell karyotypic diversity. Violin plots show the distribution of locus-level evenness values, with embedded boxplots summarizing the median and interquartile range. The in silico negative control shows the expected absence of CN heterogeneity, whereas GIST-T1 and GIST-VH715 populations show widespread CN diversity generated during outgrowth. **(F)** Size-category distribution of de novo CN segments contributing to ongoing CNb in each parental or clonal population. For each cell, newly acquired SCNAs were classified as small/intermediate-scale or large-scale events, and the fraction of ongoing CNb attributable to each size category is shown. Small/intermediate-scale events are used as a surrogate of structural CIN, whereas large-scale events are used as a surrogate of numerical CIN. Each point represents one sequenced single cell, boxplots summarize the distribution within each population, and diamond-shaped markers indicate cells with subclonal WGD events. Statistical comparisons between SCNA size categories are indicated above each population. **(G,H)** Quantification of anaphase segregation errors by immunofluorescence in hTERT-RPE1, GIST-T1 and GIST-VH715 cells. hTERT-RPE1 cells are included as a low-CIN reference. **(G)** Frequency of abnormal anaphases with segregation errors. Bars summarize the average segregation-error rate across biological triplicates. **(H)** Composition of segregation-error classes among abnormal anaphases. Stacked bars show the relative proportion of centric lagging chromosomes, acentric lagging fragments, chromosome bridges and mixed events in each cell line. Numbers above bars indicate the total number of abnormal anaphases analyzed, and numbers within bars indicate event counts for each error class. **(I,J)** Quantification of centrosome abnormalities in mitotic cells from hTERT-RPE1, GIST-T1 and GIST-VH715. **(I)** Frequency of mitoses with centrosome abnormalities. Bars summarize the average abnormality rate across biological triplicates. **(J)** Composition of centrosome-abnormality classes among abnormal mitoses. Stacked bars show the relative proportion of abnormal bipolar mitoses with symmetric or asymmetric centriole defects and multipolar mitoses with normal/symmetric or altered/asymmetric centrosome configurations. Numbers above bars indicate the total number of abnormal mitoses analyzed, and numbers within bars indicate event counts for each category. **(K)** Phylogenetic divergence between paired patient biopsies from GISTomics and HMF-GIST, stratified by TKI exposure category: untreated synchronous biopsies, pairs with only the second biopsy collected after TKI exposure, and pairs in which both biopsies were TKI-pretreated. Normalized relative branch-length distance, derived from CN event-based phylogenies, summarizes the degree of karyotypic divergence between paired biopsies. Lower distances indicate more similar karyotypes and are compatible with convergent evolution or treatment-associated selection bottlenecks. Representative paired-biopsy cases are shown below, integrating clinical treatment history with truncal and private somatic alterations in biopsies A and B. Loss-of-function alterations caused by SCNA and/or mutation are shown in blue, gain-of-function alterations in red, and copy-neutral LOH events in black; subclonal WGD events are also annotated. H042 illustrates a low-divergence case in which both biopsies were TKI-pretreated and one progressing biopsy lacks private KIT secondary mutations, while both biopsies carry private CIN-derived alterations that may be associated with TKI adaptation and/or aggressive tumor phenotypes. Similarly, G017 illustrates a high-divergence case with truncal KIT secondary resistance mutations and additional private CIN-derived alterations, suggesting that CIN may seed candidate adaptive or progression-associated SCNAs beyond canonical KIT-mediated resistance. **(L)** Heatmap of SCNAs affecting selected candidate genes potentially implicated in TKI adaptation across paired biopsies. Each row represents one biopsy from a paired case, with biopsies A and B shown for each patient. Columns indicate selected oncogenes and tumor suppressors of interest. The heatmap highlights patient-level patterns of shared, acquired or private CIN-derived alterations, supporting the possibility that ongoing CIN may seed candidate adaptive or progression-associated SCNAs beyond canonical KIT-mediated resistance. Notably, untreated synchronous cases G010 and G012 already show divergent private SCNA profiles affecting genes potentially related to TKI adaptation, indicating that CIN-driven karyotypic diversification can generate candidate adaptive alterations before TKI exposure.

We next quantified how rapidly clonal populations evolved, calculating the average number of novel SCNAs generated per cell division as a measure of ongoing CIN rate. This revealed clone-specific CIN dynamics, with GIST-T1 C2 and GIST-VH715 C1 accumulating *de novo* SCNAs faster than sister populations despite sharing the same parental background (**Fig. 6C**). Single-cell pairwise CN differences and Shannon evenness (SE) values across genomic bins showed that ongoing CIN rapidly regenerated substantial intrapopulation diversity (**Fig. 6D-E**). Although subclonal WGD events contributed strongly to pairwise divergence, clones without WGD also maintained pronounced CN variability, indicating continuous generation of heterogeneous subclones. After ~18 divisions, clonal populations recovered more than 70% of parental heterogeneity measured by SE, with some clones reaching or exceeding parental diversity levels. Regions with consistently high SE were conserved within each model, suggesting model-specific CIN-prone loci that repeatedly fuel karyotypic diversification (**Suppl. Fig. 27**).

To characterize underlying cellular mechanisms leading to CIN in GIST, we first decomposed *de novo* SCNAs by segment size. Small-to-intermediate-scale alterations contributed the largest fraction of ongoing CNb, consistent with a strong contribution of structural CIN, whereas large-scale alterations accounted for new aneuploidies and ongoing FGA, supporting a parallel contribution of numerical CIN (**Fig. 6F**). These patterns resembled the segment-size architecture observed in patient tumors (**Fig. 3F**). We next assessed whether these genomic patterns were accompanied by mitotic defects. Using hTERT-RPE1 cells as a diploid, chromosomally stable control, we quantified anaphase segregation errors in GIST-T1 and GIST-VH715 and classified them as centric lagging chromosomes, acentric lagging fragments, chromosome bridges or mixed events (4). hTERT-RPE1 cells showed low baseline error rates, whereas both GIST models displayed markedly increased anaphase errors, with chromosome bridges representing a major component **(Fig. 6G,H; Suppl. Fig. 29)**. GIST-VH715 showed a higher fraction of acentric lagging fragments, while centric lagging chromosomes were more frequent in GIST-T1. Mixed events combining lagging genomic material and chromosome bridges within the same anaphase indicated that premitotic DNA damage-associated lesions and mitotic segregation errors can coexist within individual mitoses (**Suppl. Fig. 30A-C**).

Because centrosome abnormalities can promote spindle defects and chromosome missegregation, we also quantified centrosome number and centriole configurations during mitosis (38). hTERT-RPE1 cells showed low levels of centrosome defects, whereas both GIST models displayed frequent abnormalities (**Fig. 6I,J**). GIST-VH715 defects were largely confined to abnormal bipolar divisions with altered centriole configurations, while GIST-T1 showed a broader spectrum including frequent multipolar mitoses and extensive pole amplification or fragmentation (**Suppl. Fig. 30D-G**). Together, these findings provide a cellular basis for the ongoing karyotypic diversification detected by scLP-WGS, and support the contribution of both premitotic and mitotic defects to the numerical and structural CIN observed during GIST evolution.

### TKI pressure can shape CIN-driven evolution in GIST

Although CIN is clinically associated with treatment resistance in cancer, its dynamics and potential consequences due to treatment-related selective pressures remain less understood (8–10). Therefore, we interrogated whether GIST karyotypic diversity is shaped by anti-cancer agents. To interrogate whether TKI exposure shapes karyotypic diversity in GIST, we analysed 11 cases with paired biopsies from our cohorts, comprising synchronous and longitudinal sample pairs, and generated additional WGS profiles for two GISTomics cases. Pairs were classified by TKI exposure at the time of sampling: both samples treatment-naive (n=2), only the second sample TKI-exposed (n=3), and both samples TKI-exposed (n=6).

As expected, resistance to TKIs with *KIT* inhibitory activity could be primarily explained by acquired secondary *KIT* mutations, with one additional case harboring a downstream *BRAF* alteration (G039) and two pretreated biopsies lacking any identifiable mutational resistance mechanism (H036, H042) (**Suppl. Fig. 31**). Additionally, paired-biopsy phylogenies suggested that TKI exposure can reshape CIN-driven evolution, but with heterogeneous effects across cases. Most pairs in which both biopsies had been exposed to TKIs showed low relative phylogenetic distance, a pattern compatible with therapy-associated bottlenecks or karyotypic convergence after sustained treatment exposure, whereas untreated or treatment-transition pairs generally displayed higher divergence (**Fig. 6K**). Nevertheless, individual TKI-pretreated cases varied substantially. For example, H042 showed low divergence despite private CIN-derived alterations in both biopsies and absence of private *KIT* secondary mutations in one progressing sample, whereas G017 showed higher divergence with truncal *KIT* secondary resistance mutations and additional private CIN-derived alterations. These observations suggest that, beyond canonical *KIT*-mediated resistance, private CIN-derived alterations may represent candidate adaptive or progression-associated events in selected cases, although their functional contribution remains uncertain (**Fig. 6K, Suppl. Fig. 31**). Notably, untreated paired cases (G010, G012) already harbored SCNAs affecting genes implicated in TKI response or adaptive signaling, including amplifications of *FGFR1*, *PDGFRB*, *NTRK1* and *LYN*, as well as *TP53* inactivation (**Fig. 6L**). These findings suggest that CIN can seed genomic configurations with potential adaptive relevance before treatment exposure, while TKI therapy may subsequently filter this diversity through selective bottlenecks.

## Discussion

CIN is a major evolutionary force in cancer, yet its contribution to tumor evolution and progression in genomically simple, oncogene-driven malignancies remains poorly understood (1,2,12). GIST is traditionally regarded as a kinase-driven karyotypically simple sarcoma, but whose genomic evolution has remained incompletely characterized beyond KIT-mediated oncogenesis (25,26,29,31). Unexpectedly, we found that GIST progression features extensive genome remodeling in a large proportion of cases in addition to KIT/PDGFRA oncogenic dependency. Integrating patient genomic profiling, clinical data and experimental models, we identified recurrent SCNA patterns and complex rearrangements that delineate distinct evolutionary trajectories associated with tumor suppressors whose disruption favors disease progression. Furthermore, experimental models demonstrated ongoing CIN that regenerates karyotypic diversity through both pre-mitotic and mitotic defects. Together, these findings challenge the traditional view of GIST as a genomically simple sarcoma and reframe it as an RTK-driven cancer in which oncogene addiction and CIN represent complementary evolutionary forces shaping gradually tumor progression from early stages to heavily pretreated disease.

A central evolutionary insight from our study is that GISTs exhibit a prominent loss-dominant trajectory early in its evolution, with near-diploid genomes undergoing progressive allele loss and haploid LOH, followed in a subset of cases by WGD and further genomic complexity. Similar patterns of extensive chromosome loss preceding WGD are uncommon in cancer and have been described in chromophobe renal cell carcinoma and near-haploid or low-hypodiploid acute lymphoblastic leukemia (39,40). GIST, however, also exhibits substantial additional numerical and structural remodeling in WGD states. dN/dS analyses further suggest that progressive LOH may impose selective constraints on mutations affecting essential genes, supporting a model in which WGD provides increased copy-number buffering without restoring previously lost allelic diversity (13–15). Nevertheless, the absence of significant evidence for purifying selection in LOH regions prevents a definitive mechanistic interpretation. Moreover, WGD tumors with limited LOH suggest that genome erosion is not an obligatory precursor to doubling. Thus, it is conceivable that intrinsic properties of the interstitial cell of Cajal (ICC) lineage, or early alterations permissive of polyploidization, may confer tolerance to WGD independently of extensive preceding LOH (13,15,41).

Although GIST can develop extensive CIN-derived features, their acquisition is gradual and arguably linked to an initially near-diploid state arising from clonal *KIT* or *PDGFRA* gain-of-function mutations. Thus, in the context of very low TMB, recurrent SCNAs represent a major source of genomic diversity and disease progression. Prior studies, largely focused on localized disease, established recurrent chromosome losses and a set of core genes (*MAX* and *YLPM1* in 14q; *CDKN2A/B* in 9p; *DEPDC5* in 22q; *DMD* in Xp) involved in disease progression through cell cycle dysregulation and increase in metastatic potential (26,29–31,33,42,43). These early recurrent losses were confirmed and expanded in our new model of cytogenetic evolution in which additional alterations were found enriched in metastatic disease, particularly 1p and 13q losses, the latter encompassing *RB1*, suggesting potential contributions to metastatic progression beyond cell-cycle deregulation that warrant functional investigation. A large proportion of GISTs develop WGD, which amplifies this loss-dominant architecture through the accumulation of additional losses alongside more prominent gains, confirming that patterns of copy-number remodeling are preserved throughout GIST evolution and are coordinately shaped by SCNAs and complex rearrangements such as chromothripsis. This model of progression is nonetheless not lineal and rather reflects diverse co-occurrence likelihoods that may impact differently in tumor progression. Some metastatic tumors display comparatively low chromosomal complexity, thus indicating that aggressive disease can also emerge through less CIN-dependent evolutionary routes. These findings should be interpreted in light of several limitations: heterogeneous sequencing strategies and cohort composition, the largely cross-sectional nature of our genomic analyses, few longitudinal biopsies, and the fact that the timing and functional consequences of individual chromosomal alterations need to be addressed in future focused studies.

Framing GIST evolution from a CIN perspective has clinical implications for risk stratification and therapeutic resistance. Recurrent aneuploidies, broad karyotypic complexity and related transcriptional signatures have been associated with poor outcomes, mostly in localized GIST (26,30,44,45). Building on these observations, our analysis identified two specific CIN-associated features, LOH and aneuploidy burden as independent biomarkers associated with metastatic presentation and impaired overall survival, suggesting that genome-wide chromosomal alterations can capture more accurately relevant aspects of CIN biology impacting on clinical behavior, rather than individual recurrent SCNAs. Their potential clinical utility will therefore require independent validation to determine if it improves treatment decision-making beyond existing risk classifications.

Therapeutic resistance is another relevant angle, particularly in a disease driven by a heightened state of KIT driver dependence. CIN is broadly associated in cancer with therapeutic resistance, but the specific mechanistic underpinnings are not yet fully understood (8–10). Although we cannot entirely rule out a genomic drift independent of TKI pressure, SCNA phylogenic analysis of pair samples suggest two different patterns: one with low relative phylogenetic distance, compatible with karyotypic convergence; another displaying higher divergence in which private CIN-derived alterations may represent an adaptive evolutionary advantage on top of *KIT* driver mutations. Together, these observations support a model in which ongoing CIN contributes to evolutionary plasticity, while therapeutic selection may shape the persistence and expansion of chromosomally distinct tumor populations without necessarily replacing canonical KIT-dependent resistance mechanisms

Finally, single-cell clonal evolution experiments and mitotic phenotyping confirm that both pre-mitotic and mitotic defects necessarily concur in GIST for CIN emergence. Intriguingly, this occurs mostly in a p53-proficient context. Likewise, these same defects contribute to CIN propagation, with numerical CIN driving large-scale alterations (aneuploidies), and structural CIN being responsible for small-scale alterations (increased CNb), thus conforming GIST CN segment-size architecture. How CIN emerges and propagates in initially near-diploid tumor types addicted to its clonal driver, such as GIST, remains unresolved (46), and therefore future research will need to delve into the early mechanisms that favor CIN.

## Methods

### Patient cohorts and sequencing

#### GISTomics

Clinical metadata, including disease stage, primary tumor location, biopsy site and timing, TKI treatment history, and survival follow-up, were harmonized across participating centers. The use of patient samples and associated clinical data was approved by the relevant institutional review boards and conducted in accordance with applicable ethical and data-protection regulations. Written informed consent for research use of tumor material and clinical data was obtained from all patients, or samples were used under institutionally approved protocols, as applicable.

Tumor genomic DNA and RNA were extracted from fresh-frozen tumor biopsies and sequenced at the Centro Nacional de Análisis Genómico (CNAG; Barcelona, Spain). Tumor-only WES libraries were prepared using Roche NimbleGen SeqCap EZ MedExome or KAPA HyperExome capture kits and sequenced on Illumina HiSeq 2500 or NovaSeq 6000 platforms to a mean coverage of ~200x. RNA-seq libraries were prepared using the Illumina Stranded mRNA Prep kit and sequenced to a mean depth of ~60 million paired-end reads per sample, sequenced using Illumina NovaSeq 6000. Full sequencing, quality-control, and computational analysis details are provided in the Supplementary Notes.

Raw WES and RNA-seq data generated in this study have been deposited in the European Genome-phenome Archive (EGA) under study accession EGASXXXXXXXXXXX and dataset accessions EGADXXXXXXXXXXX and EGADXXXXXXXXXXX. Data are available under controlled access in accordance with participant privacy and ethical requirements.

#### HMF-GIST

Paired tumor-normal WGS data from patients with GIST were obtained from the Hartwig Medical Foundation (HMF; data release October 24, 2024). Precomputed somatic variant, structural-variant, and allele-specific copy-number outputs generated with the HMF oncoanalyser workflow were used for downstream analyses. Additional processing details are provided in the Supplementary Notes.

#### PCAWG and Genomics England

Whole-genome sequencing data from the Pan-Cancer Analysis of Whole Genomes (PCAWG), including TCGA-SARC cases, and the Genomics England 100,000 Genomes Project (GEL) were obtained and processed using the nf-core/oncoanalyser workflow. Harmonized allele-specific copy-number profiles were used for downstream analyses. Cancer entity selection, sample inclusion criteria, processing procedures, and analytical details are provided in the Supplementary Notes.

Access to controlled-access HMF, PCAWG, and GEL data was obtained under the corresponding data-access agreements and institutional approvals.

### Bioinformatics and statistical analyses

WES, WGS, and RNA-seq data were analyzed using standardized workflows for somatic variant, allele-specific copy-number, structural-variant, mutational signature, transcriptomic, and CIN analyses. Derived analyses included WGD and LOH inference, copy-number timing, chromothripsis detection, positive-selection analysis, and associations between genomic features and clinical or molecular phenotypes. Complete methodological details, including software versions, parameters, quality-control criteria, statistical models, and analysis-specific sample selection, are provided in the Supplementary Notes.

### Experimental models and assays

Experimental models and assays used to investigate ongoing CIN are described in detail in the Supplementary Notes, including cell culture, microscopy, and single-cell low-pass WGS.

## Acknowledgements

We thank the patients and their families for their participation in this study. We acknowledge CNAG for generating the GISTomics sequencing data and the VHIO Biobank, Vall d’Hebron University Hospital, University Hospital Essen, Fondazione IRCCS Istituto Nazionale dei Tumori (Milan), Centre Léon Bérard (Lyon), Maria Skłodowska-Curie National Research Institute of Oncology (Warsaw), University Hospitals Leuven, and Oslo University Hospital for providing fresh-frozen tumor samples. We also acknowledge the Hartwig Medical Foundation Data Access team, Genomics England, and the Pan-Cancer Analysis of Whole Genomes (PCAWG) Consortium for facilitating access to genomic data and resources.

This work was supported by the Instituto de Salud Carlos III (ISCIII; PI22_00720 to C.S. and PFIS fellowship FI20/00275 to D.G-P.); the European Association for Cancer Research (EACR; Travel Fellowship 815 to D.G-P.); the FERO Foundation (to C.S.); the Asociación Española Contra el Cáncer (AECC; Clínico Senior grant CLSEN20004SERR to C.S.); the CRIS Cancer Foundation (CRIS Excellence Programme, excellence2023_44 to C.S.); the AECC Scientific Foundation (TALEN246675SOBC) and the European Union through the AECC Talent Programme (GA101081298) to P.S.; Sarcoma UK (SUK26.2023 to S.M., C.S., and D.G-P.); and the TRIP Clinics initiative (Generalitat de Catalunya, IRB, and ”la Caixa” Foundation) and the Fundación Mari Paz Jiménez Casado (X Beca Trienal) both to C.S. and C.M-R.

